# Bidirectional shifts in prokaryotic genome composition are associated with mutation bias and MutY-mediated DNA repair

**DOI:** 10.64898/2026.12.29.777320

**Authors:** Ilias Georgakopoulos-Soares

## Abstract

The capacity of prokaryotic genomes to undergo rapid shifts in nucleotide composition reflects their evolutionary plasticity, yet the genetic determinants of these transitions remain poorly understood. Here, we survey 901,341 bacterial and archaeal genome assemblies representing 199,923 species clusters and identify 1,587 candidate evolutionary shifts, including 694 associated with changes of at least 10 percentage points and concordant changes across conserved genes. Across 79 shifts with sufficient population-level data, changes in rare-variant-inferred mutational equilibrium correspond to 51% of the magnitude of GC losses and 59% of that of GC gains on a logit scale. Among 2,800 gene families, the oxidative DNA damage repair gene *mutY* shows the strongest bidirectional association with compositional shifts. This association recurs in a held-out set and alternative annotation datasets, and outgroup comparisons localize the predominant GC change to lineages with inferred *mutY* gain or loss. Conserved protein composition changes approximately threefold more than in divergence-matched comparisons, and GC loss accompanies elevated protein divergence. These findings link the evolution of DNA maintenance machinery to recurrent, bidirectional reorganization of prokaryotic genome composition.

## Introduction

Genomic nucleotide composition is a fundamental property of biological sequence evolution. Across prokaryotes, the fraction of guanine and cytosine (GC) varies from approximately 13% to 77%, influencing synonymous codon usage, amino-acid composition and the organization of genetic information. The genetic code couples nucleotide and protein composition, and shifts in GC content are associated with changes in tRNA gene content and the loss of tRNA modifications (Knight et al. 2001; Diwan and Agashe 2018). Although GC content is often conserved among closely related species, substantial departures from this phylogenetic pattern raise a central question: which evolutionary processes allow genome composition to change markedly over comparatively short branches of the tree of life?

Genome composition reflects the interplay between the production of mutations and their subsequent transmission and fixation. Comparative polymorphism studies established a widespread mutational bias toward AT, including in GC-rich bacteria (Hershberg and Petrov 2010; Hildebrand et al. 2010). Direct mutation-accumulation studies subsequently demonstrated substantial variation in the magnitude and direction of mutation bias, while showing that mutation alone frequently fails to explain observed GC content (Long et al. 2018). Selection on nucleotide composition, codon usage and GC-biased gene conversion have been proposed as complementary explanations (Lassalle et al. 2015). Recent evidence from 145 bacterial species favors an effect of recombination on the efficacy of selection rather than GC-biased gene conversion in that dataset (Torrance et al. 2025). The relative contributions of these processes during major compositional transitions remain poorly quantified.

A complementary perspective considers GC content as a dynamic evolutionary trait rather than a static species characteristic. Mahajan and Agashe (2022) showed that models incorporating evolutionary jumps better describe GC evolution in several bacterial clades than exclusively gradual models, identifying both GC gains and losses. This work established a framework for investigating lineage-specific transitions, but the genetic correlates of such transitions remain incompletely characterized across prokaryotic diversity. Comparative studies have linked genome composition to the presence of DNA maintenance pathways, including non-homologous end joining (Weissman et al. 2019), replication and repair machinery (Teng et al. 2023) and lineage-specific loss of base-excision repair (Serra Moncadas et al. 2026). These observations motivate a transition-centered analysis that distinguishes genes associated with extant GC content from those associated with its evolutionary change.

The base-excision repair gene *mutY* is of particular interest because its encoded DNA glycosylase suppresses G:C-to-T:A transversions arising from oxidative guanine damage. Previous comparisons of 699 bacterial genomes identified positive associations of *mutM* and *mutY* with GC content, but phylogenetic analyses indicated a complex relationship (Garcia-Gonzalez et al. 2012). Acosta et al. (2015) further proposed that genome reduction leads to loss of repair genes and, indirectly, to lower GC content. Experimental data demonstrate that repair perturbations can alter mutation spectra (Lind and Andersson 2008; Foster et al. 2015; Sane et al. 2023), whereas a subsequent comparative analysis found little consistent evidence for effects of individual repair genes on natural bacterial polymorphism; notably, no independent *mutY* contrasts were available in that dataset (Kalogiannis and Eyre-Walker 2024). It remains unclear whether *mutY* presence is primarily a correlate of genome size, ancestry or ecology, or whether its evolutionary turnover is repeatedly associated with directional changes in genome composition.

Disentangling these evolutionary processes requires an integrative framework combining phylogenetic contrasts to identify compositional transitions, population-level variation to infer contemporary mutation biases, and comparative gene-family analyses to distinguish specific genetic associations from broader changes in genome content. In particular, reciprocal associations with GC gain and loss would be more informative than associations with genome reduction alone, although even bidirectional associations cannot establish the temporal order or causality of gene turnover and compositional change.

Here, we use the Genome Taxonomy Database (GTDB) release 232, comprising 901,341 assemblies assigned to 199,923 species clusters, to investigate evolutionary shifts in GC content across Bacteria and Archaea (Parks et al. 2025; GTDB 2026). We detect shifts in genomic GC content and characterize them at fourfold-degenerate sites in conserved genes to reduce the influence of accessory DNA and assembly artifacts, and integrate phylogenetic shift detection with rare-variant spectra, gene-family-wide association analyses, outgroup comparisons, published mutation-accumulation data and selected raw-read checks. We find that major compositional transitions are associated with persistent changes in substitution patterns, that *mutY* is the highest-ranked bidirectional genetic correlate in our shift-centered scan, and that compositional change extends to conserved proteins. These findings provide a comparative framework for investigating how the evolution of DNA maintenance systems contributes to genome evolution.

## Results

### Large compositional shifts recur across the prokaryotic phylogeny

To identify departures from gradual compositional evolution, we compared the inferred GC content below each branch of the GTDB reference trees with the state expected from the remainder of the tree under a Brownian-motion model. Among 174,698 quality-filtered species representatives, this procedure identified 1,587 candidate shifts across 62 phyla. In contrast, when the full procedure was repeated on 1,000 data sets simulated under the fitted gradual-evolution model on the same trees, it detected a mean of 0.19 shifts per simulation. No shift was detected in 829 simulations, and the maximum was three (Methods).

Large, well-supported shifts were defined as those involving a genomic GC difference of at least 10 percentage points, concordant directional changes in at least 80% of conserved genes, and support from either at least two species or a genome with estimated completeness of at least 90%. This yielded 694 shifts (Fig. 1a; Supplementary Table 1). Losses outnumbered gains (446 versus 248), particularly among shifts of 20 points or more (114 versus 39). Losses began from higher GC (median 60.1%) than gains (median 42.4%).

**Figure 1.**
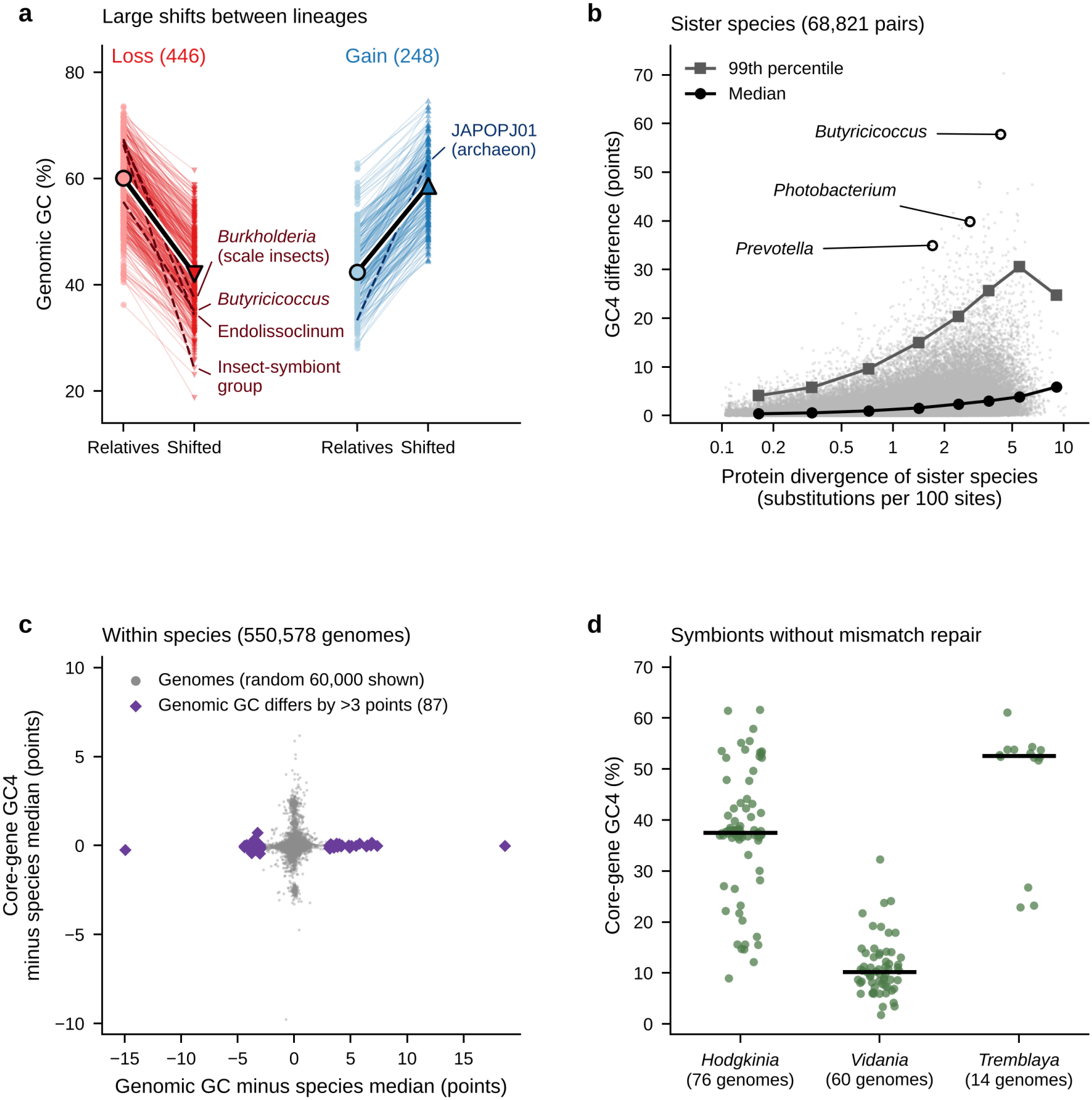
Large GC shifts between and within species. (a) Genomic GC of unshifted relatives and of the shifted lineage for each of 694 large shifts, joined by a thin line. Thick lines join the medians of all losses and all gains, and dashed lines mark named examples. (b) Difference in GC at fourfold-degenerate sites (GC4) between sister species against protein divergence; selected pairs are labeled. (c) Genomic GC and core-gene GC4 of each genome, both relative to the species median. Purple diamonds mark genomes whose genomic GC differs by more than 3 points. (d) Core-gene GC4 of insect symbionts with no detectable mismatch-repair genes; each dot is a genome and bars show medians.

Whole-genome GC content closely corresponded to conserved-gene composition (residual standard deviation, 1.1 percentage points), arguing against contamination or accessory DNA as the sole explanation for these interspecific differences. Shift detection was sensitive to the branch-length metric: using relative evolutionary divergence to rescale branches recovered 461 of the 694 large shifts on the same branch. It was less sensitive to the scale of GC. Because GC content is bounded between 0 and 100%, we repeated the detection on logit-transformed GC, which recovered 603 of the 694 large shifts on the same branch, including 140 of the 153 of at least 20 points. The conclusions were consistent on both scales (Methods), and we report the results for untransformed GC. We therefore interpret the inferred shifts as large departures from the specified gradual model rather than direct observations of instantaneous evolutionary changes.

### The most extreme shifts involve symbionts, gut bacteria and archaea

The largest shift within a genus was a loss of 33.1 points in *Candidatus* Endolissoclinum faulkneri, a symbiont of sea squirts (Table 1). GTDB places it with the free-living genus *Thalassobaculum*, consistent with the 94% 16S rRNA identity reported previously (Kwan et al. 2012). *Burkholderia* symbionts of scale insects showed a similar loss of 29.5 points; their unusually low GC has been described (Michalik et al. 2023).

**Table 1.** Selected extreme shifts. Values are medians for unshifted relatives and the shifted lineage. Changes were calculated before rounding.

| **Lineage** | **Genomic GC (%)** | **Change (points)** | **GC4 (%)** | **Genome size (Mb)** | **Support** |
|---|---|---|---|---|---|
| *Zinderia*, *Profftella* and *Tremblaya* (insect symbionts) | 66.4 → 24.3 | −42.1 | 91 → 12 | 5.3 → 0.3 | Six species; grouping uncertain |
| *Ca.* Endolissoclinum faulkneri (sea-squirt symbiont) | 67.4 → 34.3 | −33.1 | 93 → 28 | 5.0 → 1.5 | Two complete genomes |
| *Burkholderia* symbionts of scale insects | 67.0 → 37.5 | −29.5 | 91 → 26 | 7.4 → 0.9 | Two species |
| *Butyricicoccus* lineage (chicken gut) | 55.6 → 35.1 | −20.5 | 79 → 17 | 2.7 → 2.0 | Four species |
| *Nitrosopumilus*, including sponge symbionts | 34.0 → 59.7 | +25.6 | 12 → 76 | 1.7 → 2.1 | Eleven species |
| Nitrosopumilaceae JAPOPJ01 | 33.3 → 63.4 | +30.1 | 14 → 89 | 1.7 → 1.9 | One single-contig genome |

Extreme change was not confined to symbionts. A *Butyricicoccus* lineage lost 20.5 points while retaining 90% coding density, and differed from its relatives by only about 4 substitutions per 100 protein sites. The cultured species *Photobacterium damselae* and its closest sister differed by 13 points (Fig. 1b). Between them, net change toward AT equaled 88% of all differing fourfold-degenerate sites. Gains of 20 points or more arose in five separate Nitrosopumilaceae shifts, some of which include sponge symbionts.

### Extreme within-species GC deviations are largely restricted to accessory sequence

Among 550,578 assemblies from species with at least five quality-filtered genomes, 87 differed from the species median genomic GC content by more than 3 percentage points. None displayed a mean conserved-gene GC deviation exceeding 1 percentage point (Fig. 1c), and their median genome size was 1.47-fold the species median. These observations are consistent with contributions from contamination, plasmids or other accessory DNA rather than a coordinated shift in core-genome composition. Conserved-gene composition also varied in some genomes: 3,080 differed from their species median by more than 2 percentage points. Such deviations typically involved a single gene, consistent with localized recombination or other locus-specific effects rather than a genome-wide compositional transition.

### Compositional transitions coincide with persistent changes in substitution spectra

We assigned substitutions at fourfold-degenerate sites to 133 GC-losing and 91 GC-gaining branches (Fig. 2a). On GC-losing branches, both routes from G:C to A:T or T:A increased relative to unshifted lineages (1.7-fold for G:C→A:T and 1.9-fold for G:C→T:A). Both reverse routes decreased (0.37-fold and 0.46-fold). GC-gaining branches showed the opposite pattern. The new pattern persisted after the shift. Within 97 GC-losing clades, recent substitutions were leading toward 38% GC4, compared with 72% in relatives, and all 97 had changed in the expected direction. In 48 GC-gaining clades the values were 76% and 44% (47 of 48 in the expected direction). The same analysis flagged 101 species triplets leading far below their present GC (Fig. 2b). These included *Mycobacterium lepromatosis*, *Sodalis* and *Serratia symbiotica*, whose host-restricted lifestyles were not used in the analysis.

**Figure 2.**
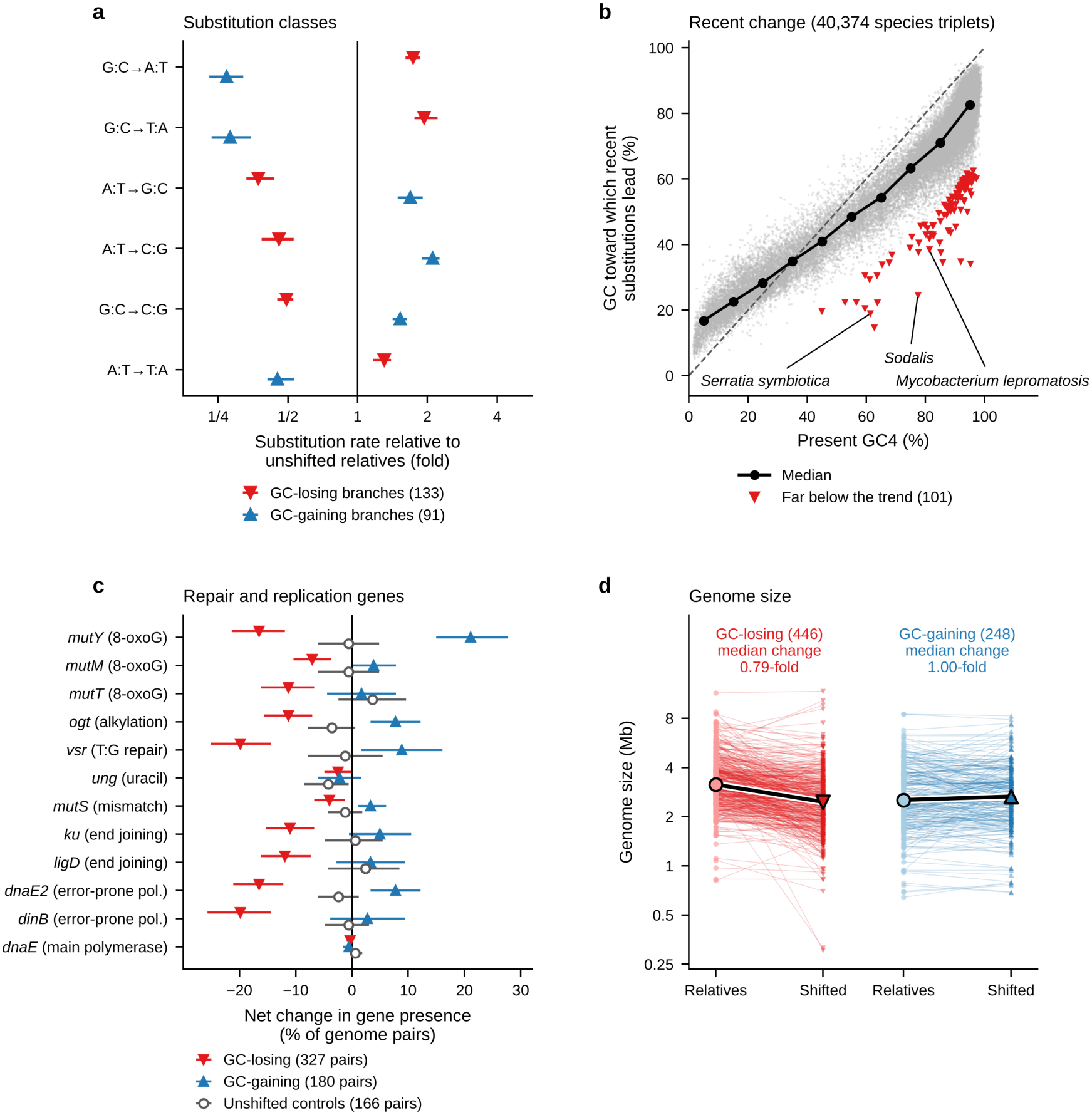
Substitution patterns, repair genes and genome size in shifted lineages. (a) Rate of each substitution class per unit divergence on shifted branches, relative to unshifted relatives (median). (b) GC toward which recent substitutions lead, against present GC4. The dashed line marks equality. (c) Net change in the presence of selected repair and replication genes in all 507 shifts tested and in control pairs. 8-oxoG, oxidized guanine; pol., polymerase. (d) Genome size of unshifted relatives and of the shifted lineage for each of 694 large shifts, joined by a thin line. Thick lines join medians, and fold changes are medians of the paired ratios. Bars in a and c are bootstrap 95% confidence intervals.

### Rare-variant spectra track a substantial fraction of compositional differences

To investigate whether contemporary mutation biases accompany long-term compositional evolution, we analyzed 1.38 million singleton variants at fourfold-degenerate sites across 5,168 prokaryotic species. These variants, each detected in only one of the genomes sampled for a given species, provide a proxy for recent mutational processes, although their distribution may also reflect selection, recombination, sampling and assembly error. Across 5,168 species, the GC equilibrium implied by rare-variant spectra increased from 13% in the most AT-rich group to 65% in the most GC-rich group, whereas observed GC at fourfold-degenerate sites increased from 6% to 93% (Fig. 3b). Thus, variation in the rare-variant spectrum tracks extant composition but does not fully recapitulate its range.

**Figure 3.**
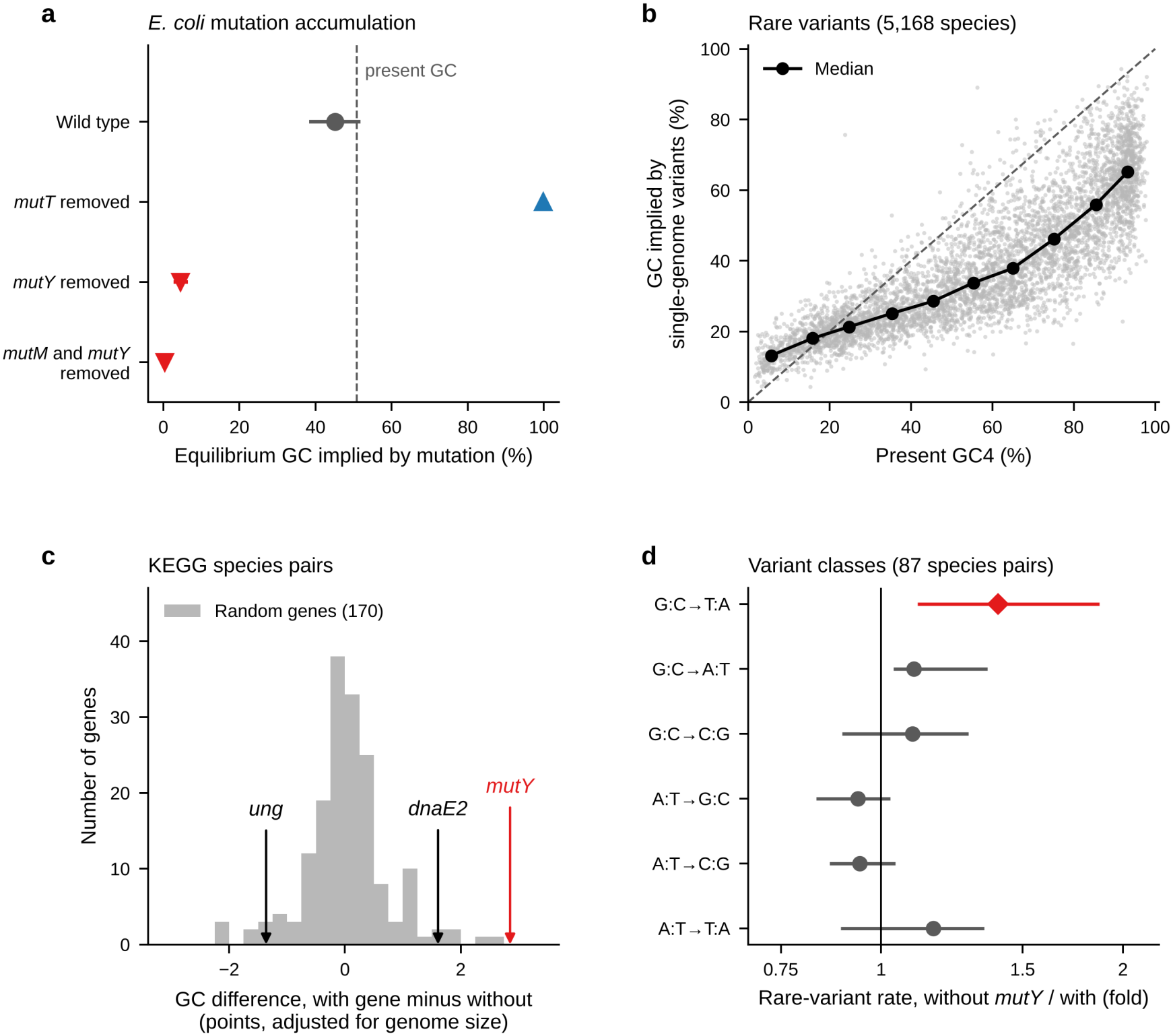
Complementary evidence on mutation bias and *mutY*. (a) Equilibrium GC implied by mutation in *E. coli* strains, from published counts (95% Poisson confidence intervals; some are narrower than the symbols). (b) GC implied by variants found in single genomes, against present GC4. The dashed line marks equality. (c) GC difference between species with and without a gene, adjusted for genome size, for random genes and three selected repair or replication genes. (d) Rate of each class of rare variant in species without *mutY* relative to species with it, not adjusted for GC (median, bootstrap 95% confidence interval).

Sufficient rare-variant data were available on both sides of 79 shifts (Supplementary Table 2). On the logit scale, the aggregate change in rare-variant-implied GC equilibrium corresponded to 51% of the observed compositional difference across 52 GC losses (95% confidence interval, 45–57%) and 59% across 27 GC gains (45–76%). Estimates ranged from 38% to 71% across subsets defined by data type and depth. These ratios quantify the concordance between differences in contemporary mutation proxies and extant composition in the sampled shifts; they do not constitute a causal decomposition. The remaining discrepancy can reflect differential fixation, non-equilibrium dynamics or limitations of the mutation proxy.

### *mutY* shows a reciprocal association with GC loss and gain

We investigated 37 DNA repair and replication genes in paired genomes representing shifted and unshifted lineages and in 166 control pairs without a large shift (Table 2; Fig. 2c; Supplementary Table 3). The initial analysis included 349 shifts, prioritized by magnitude, and the same procedure was subsequently applied to the remaining 158 eligible shifts as a held-out replication set. Several DNA maintenance genes were depleted in GC-losing lineages, including genes involved in the repair of oxidized and alkylated bases and non-homologous end joining.

**Table 2.**
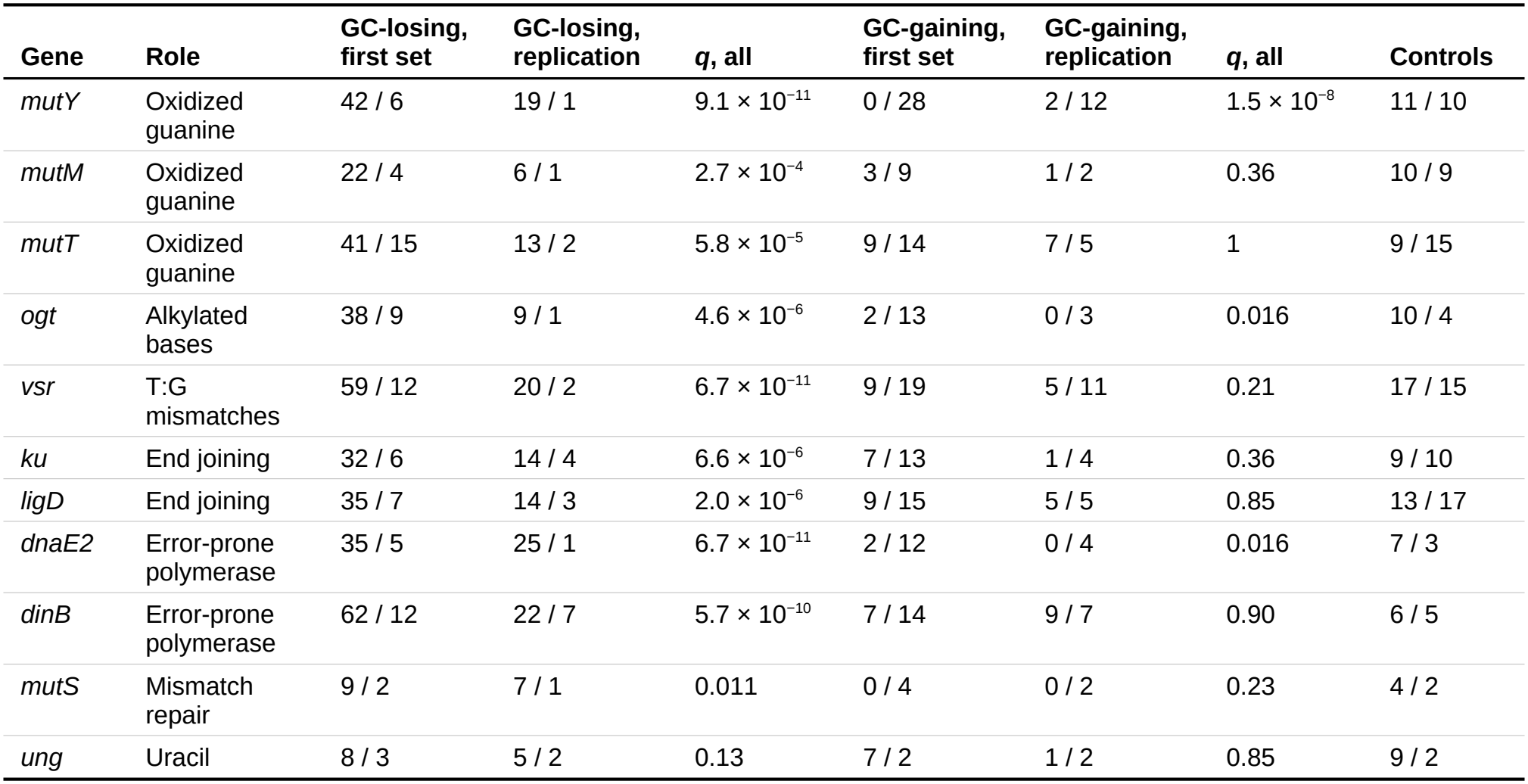
Repair genes in shifted lineages. Each cell gives the number of genome pairs in which the shifted lineage lacks the gene / uniquely has it. The first set has 233 GC-losing and 116 GC-gaining pairs, and the replication set has 94 and 64. *q* values are for all 507 shifts, corrected across 37 genes.

| **Gene** | **Role** | **GC-losing, first set** | **GC-losing, replication** | ***q*, all** | **GC-gaining, first set** | **GC-gaining, replication** | ***q*, all** | **Controls** |
|---|---|---|---|---|---|---|---|---|
| *mutY* | Oxidized guanine | 42 / 6 | 19 / 1 | 9.1 × 10<sup>−11</sup> | 0 / 28 | 2 / 12 | 1.5 × 10<sup>−8</sup> | 11 / 10 |
| *mutM* | Oxidized guanine | 22 / 4 | 6 / 1 | 2.7 × 10<sup>−4</sup> | 3 / 9 | 1 / 2 | 0.36 | 10 / 9 |
| *mutT* | Oxidized guanine | 41 / 15 | 13 / 2 | 5.8 × 10<sup>−5</sup> | 9 / 14 | 7 / 5 | 1 | 9 / 15 |
| *ogt* | Alkylated bases | 38 / 9 | 9 / 1 | 4.6 × 10<sup>−6</sup> | 2 / 13 | 0 / 3 | 0.016 | 10 / 4 |
| *vsr* | T:G mismatches | 59 / 12 | 20 / 2 | 6.7 × 10<sup>−11</sup> | 9 / 19 | 5 / 11 | 0.21 | 17 / 15 |
| *ku* | End joining | 32 / 6 | 14 / 4 | 6.6 × 10<sup>−6</sup> | 7 / 13 | 1 / 4 | 0.36 | 9 / 10 |
| *ligD* | End joining | 35 / 7 | 14 / 3 | 2.0 × 10<sup>−6</sup> | 9 / 15 | 5 / 5 | 0.85 | 13 / 17 |
| *dnaE2* | Error-prone polymerase | 35 / 5 | 25 / 1 | 6.7 × 10<sup>−11</sup> | 2 / 12 | 0 / 4 | 0.016 | 7 / 3 |
| *dinB* | Error-prone polymerase | 62 / 12 | 22 / 7 | 5.7 × 10<sup>−10</sup> | 7 / 14 | 9 / 7 | 0.90 | 6 / 5 |
| *mutS* | Mismatch repair | 9 / 2 | 7 / 1 | 0.011 | 0 / 4 | 0 / 2 | 0.23 | 4 / 2 |
| *ung* | Uracil | 8 / 3 | 5 / 2 | 0.13 | 7 / 2 | 1 / 2 | 0.85 | 9 / 2 |

In the initial set, *mutY* was the only candidate with a significant association in both directions. Among GC-losing pairs, *mutY* was absent only in the shifted genome in 42 cases and present only in that genome in six. In GC-gaining pairs, it was present only in the shifted genome in 28 cases, with no reciprocal case. These directional asymmetries recurred in the held-out set (19 versus one among losses, *P* = 4 × 10^−5^; two versus 12 among gains, *P* = 0.013). Across all 507 shifts, *ogt* and *dnaE2* also showed significant bidirectional associations, although evidence for GC gain was weaker. The *mutY*-associated GC gains were distributed across 15 phyla.

The association was not universal: among GC-losing lineages whose unshifted relative carried *mutY*, only 25% lacked the gene, compared with 10% of controls. Differences in *mutY* presence became more frequent with increasing magnitude of GC loss, from 11% for losses of 10–12.5 percentage points to 32% for losses of at least 20 points (*P* = 7 × 10^−4^; Supplementary Fig. 1d; Supplementary Table 4). Associations with most other gene losses weakened in comparisons of similarly sized genomes, suggesting a contribution from genome reduction. GC-losing genomes were a median 0.79-fold the size of their relatives, but 43% remained within 0.8–1.25-fold (Fig. 2d).

### The *mutY* association persists in sensitivity analyses of genome size, quality and oxygen-related genes

We repeated the *mutY* test under several restrictions (Supplementary Fig. 1a; Supplementary Table 5). Among pairs of similar genome size, the counts were 14 / 2 for losses (*P* = 0.004; *q* = 0.05) and 1 / 22 for gains (*q* = 2 × 10^−4^). Using one pair per family gave 36 / 6 and 1 / 32. Pairs in which both genomes were at least 99% complete gave 19 / 1 and 0 / 11. Among isolate genomes alone, the loss association remained (12 / 0), but gains were too few to test (1 / 5). A search of all six reading frames found near-complete *mutY*-like sequences in 7 of 108 genomes that had been scored as lacking the gene, and partial matches that we could not resolve in another 38. Counting the 7 as present gave 61 / 6 and 1 / 35.

Oxygen use could link *mutY* and GC, because anaerobes face less oxidative damage and obligate aerobes have higher GC than other prokaryotes (Aslam et al. 2019). However, *mutY* remained associated with GC loss (35 / 5) and gain (0 / 33) in pairs with the same terminal oxidases. In species pairs from the COG 2024 collection, adjusting for five oxygen-related genes barely changed the GC difference associated with *mutY* (3.8 to 3.7 points).

In an exploratory comparison, the difference was larger between species that both lacked terminal oxidases (5.7 points, 64 pairs) than between species that both had the heme-copper oxidase (1.6 points, 61 pairs; interaction *P* = 0.001; Supplementary Fig. 1b; Supplementary Table 6). We did not predict this pattern and do not know its cause.

### Complementary datasets corroborate the *mutY* association but provide mixed mechanistic evidence

#### Alternative orthology annotations

Using KEGG orthology assignments for 7,923 species, we identified 365 non-overlapping species pairs differing in *mutY* presence. Species with *mutY* had higher GC in 69% of pairs, with a mean difference of 4.1 percentage points (*P* = 6 × 10^−13^). Following adjustment for genome size, the estimated difference was 2.9 points, larger than for any of the 170 randomly selected comparison genes (Fig. 3c; Supplementary Table 7). Excluding all species used in the initial shift set retained 350 pairs and an adjusted difference of 2.5 points. This analysis provides complementary support using alternative annotations and contrasts, rather than a wholly independent genome collection.

#### Laboratory experiments

We calculated the equilibrium GC implied by published mutation counts from *E. coli* mutation-accumulation lines (Foster et al. 2015). It was 45% for the wild type, 4.5% without *mutY* and 0.4% without *mutM* and *mutY* (Fig. 3a). Loss of *mutT* had the opposite effect, giving 99.8%. In the 50,000-generation evolution experiment (Tenaillon et al. 2016), the two populations that lost *mutT* gained a net 960 and 2,342 G:C pairs. Clones from the six populations without a point-mutator phenotype changed by −18 to +6.

#### Natural population variation

Across 87 species pairs differing in *mutY*, species without the gene showed a higher relative rate of G:C→T:A rare variants, consistent with the known function of MutY (median 1.4-fold, 95% confidence interval, 1.1–1.9; Fig. 3d). After adjustment for GC content, the estimate was 1.24-fold (1.07–1.44). However, the ratio of G:C→T:A to G:C→A:T did not differ detectably in the subset of 41 pairs with similar GC content (*P* = 0.96). Thus, natural population data provide additional support for a mutational link, but do not establish an effect independent of genome composition and other lineage-specific variables.

### Gene-family-wide scans prioritize *mutY* as a correlate of compositional transitions

To assess whether *mutY* remained exceptional beyond a candidate set of DNA maintenance genes, we evaluated all sufficiently variable gene families represented in the COG database using a bidirectional association score.

In the 507 shifted lineages, *mutY* ranked first of 2,800 families for being both missing from GC-losing lineages and present in GC-gaining ones (Fig. 4a; Supplementary Table 8). It also ranked first with one pair per family, among pairs of similar genome size, and in the replication set alone.

**Figure 4.**
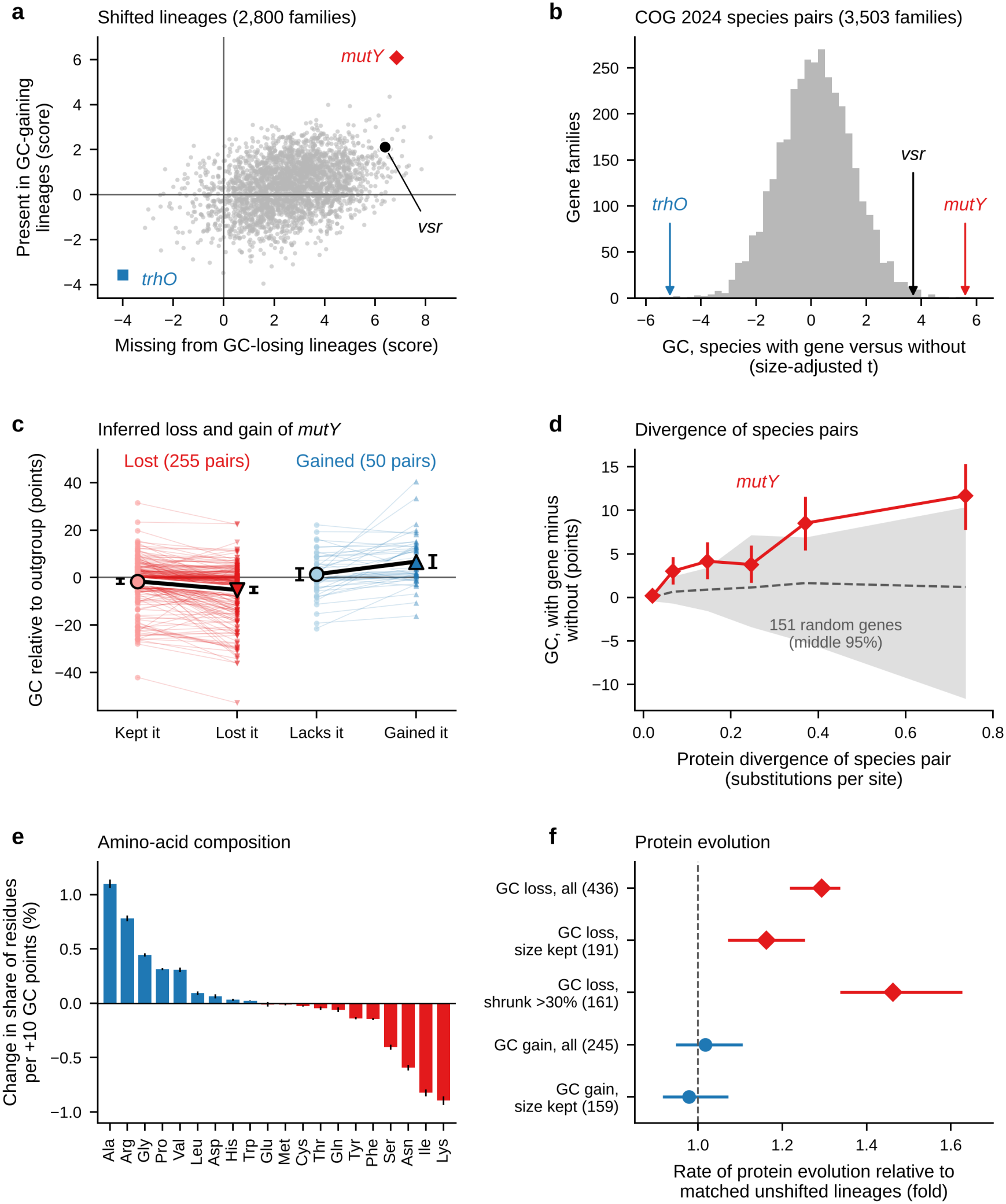
Gene-family scans and the consequences of GC shifts. (a) Scores for gene families in 507 shifted lineages. Higher values mean that a family is more often missing from GC-losing lineages (horizontal) or present only in GC-gaining ones (vertical). (b) Size-adjusted association of gene families with GC in non-overlapping species pairs. (c) GC relative to the outgroup in the two species of each pair, joined by a thin line, after inferred loss or gain of *mutY*. Thick lines join means. (d) GC difference between species with and without *mutY*, by protein divergence (mean). The band is the middle 95% of 151 random gene families, and the dashed line is their median. (e) Change in amino-acid share of conserved proteins per 10-point rise in GC, across 694 large shifts. (f) Rate of protein evolution relative to matched unshifted lineages (median); numbers of shifts are in parentheses. Bars in c–f are 95% confidence intervals.

In paired comparisons of 2,273 species from the COG 2024 collection, *mutY* also ranked first, of 3,503 families (Fig. 4b; Supplementary Table 9). It ranked first to sixth in six alternative versions of this scan, and fifth when every genome used in the shift analysis was excluded. Test statistics varied more than expected by chance (robust standard deviation 1.33), so its rank is more informative than its nominal *q* value (2.5 × 10^−4^).

Phylogenetic regression across species, which addresses extant GC content rather than discrete transitions, yielded a less specific association. Presence of *mutY* corresponded to 2.1 percentage points higher GC (standard error, 0.4; *t* = 5.1), ranking 49th among 3,503 families (Supplementary Fig. 1c; Supplementary Table 10). In 7,908 KEGG species, the estimate was 0.45 points (standard error, 0.11). Thus, *mutY* is particularly prominent in the shift-centered analyses, whereas the GC content of extant genomes is associated with a broader set of genes.

The scans also identified a gene with the opposite pattern. *trhO* had the strongest association with low GC in shifted lineages and the second strongest in the COG 2024 species pairs. TrhO and TrhP perform the first step of a wobble-uridine modification that expands tRNA decoding (Sakai et al. 2019). The family containing TrhP followed the same direction in shifted lineages (*q* = 0.008), but not significantly in the species pairs (*q* = 0.16).

Gene-content differences also discriminated between GC losses and gains in phyla withheld from model fitting (area under the receiver operating characteristic curve, 0.82; 95% confidence interval, 0.79–0.86), compared with 0.69 for genome size alone. Exclusion of *mutY* did not change the area under the curve (0.82), indicating that discriminatory information is distributed across gene families. Because these models use extant gene-content differences, they classify observed transitions and do not demonstrate prospective prediction or causation.

### Outgroup comparisons localize GC change to lineages with inferred *mutY* turnover

To distinguish evolutionary gene turnover from differences inherited from a common ancestor, we used outgroups to infer ancestral *mutY* presence or absence in 305 KEGG species pairs (Fig. 4c; Supplementary Table 11). For 255 inferred losses, the lineage lacking *mutY* had GC content 5.2 percentage points below the outgroup median (95% confidence interval, 3.9–6.5), compared with 1.6 points below (0.5–2.7) in the sister lineage retaining the gene. For 50 inferred gains, GC was 6.7 points above the outgroup median (4.0–9.6) in the lineage acquiring *mutY* and 1.4 points above (−1.1 to 3.9) in the sister lineage lacking it. None of the 141 randomly selected comparison families matched the bidirectional pattern of *mutY*. These results localize the greater compositional difference to the lineage with inferred gene turnover, but do not determine the sequence of events along that lineage. The GC difference associated with *mutY* also grew with divergence (Fig. 4d). It averaged 0.15 points between the closest species (divergence up to 0.05) and 11.7 points beyond 0.5 substitutions per site. The increase remained after adjustment for genome size (*P* = 3 × 10^−4^). It was exceeded by 1 of 151 random families in KEGG, and by 68 of 3,503 families in the COG 2024 species pairs. This divergence-dependent pattern is consistent with the progressive accumulation of compositional differences following the evolutionary gain or loss of *mutY*. However, the gap between present GC and the equilibrium implied by recent substitutions did not differ detectably between species lacking *mutY* and those carrying it (142 versus 820 species triplets, *P* = 0.41), so the order of events remains unresolved.

### Compositional transitions extend to conserved proteins and accompany asymmetric protein divergence

Across large shifts, the total variation distance between amino-acid frequency distributions of conserved proteins was a median 4.7 percentage points (interquartile range, 3.3–7.1). Relative to unshifted comparisons at the same protein divergence, this distance was 2.9-fold greater for GC losses and 2.7-fold greater for gains. Each 10-percentage-point increase in GC was associated with increases in alanine and arginine frequencies of 1.10 and 0.78 points, respectively, and decreases in lysine and isoleucine frequencies of 0.90 and 0.82 points (Fig. 4e; Supplementary Table 12). In 507 genome pairs, whole-proteome composition differed more extensively than conserved-protein composition (median distances, 7.2 versus 4.8 percentage points). These distances quantify redistribution of amino-acid frequencies, not the fraction of sites inferred to have substituted. GC-losing lineages exhibited greater relative protein branch lengths than matched unshifted lineages (1.29-fold, 95% confidence interval, 1.22–1.34; Fig. 4f; Supplementary Table 13). The association persisted in lineages that maintained genome size (1.16-fold, 1.07–1.25). GC-gaining lineages showed no overall increase (1.02-fold, 0.95–1.11), although the 38 gains of at least 20 percentage points showed elevated relative branch lengths (1.20-fold, 1.01–1.42). These results suggest an asymmetry in protein evolution accompanying GC losses and gains, conditional on the reference phylogeny and branch-length model. Broad habitat did not distinguish shifted lineages from their relatives. Among species with an informative isolation source, 33% were host-associated in GC-losing lineages and 35% in their relatives. The corresponding values for GC gains were both 39%.

### Reduced DNA repair repertoires are compatible with diverse GC compositions

The cicada symbiont *Hodgkinia* lacks detectable repair enzymes (McCutcheon et al. 2009). We detected none of *mutS*, *mutL*, *recA*, *mutY*, *mutM* or *ung* in 76 well-assembled genomes. Their core-gene GC4 nevertheless ranged from 9% to 62%, and genomic GC from 18.4% to 58.4% (Fig. 1d). The symbionts *Vidania* and *Tremblaya* also varied widely, from 2% to 32% and from 23% to 61% respectively. The most divergent *Hodgkinia* genomes shared only about 50% protein identity, so this range spans deep divergence under one species name.

### Raw reads support the composition of two symbionts and one cultured species

Sequencing reads from an independent study of the hemlock woolly adelgid covered all 500-bp windows of the *Candidatus* Pseudomonas adelgestsugas genome at 99.9% sequence identity and yielded a GC content of 39.5%, consistent with the published assembly (Weglarz et al. 2018; Supplementary Table 14). Reads underlying the *Burkholderia* symbiont assembly also corroborated its genomic composition (37.5% GC, 26-fold coverage), while seven separate sequencing submissions for *P. damselae* yielded GC contents of 40.9–42.0%. Independent validation of the *Endolissoclinum* assembly was inconclusive because the symbiont was not detected in sequencing reads from two additional *Lissoclinum patella* specimens. Together, these raw-read analyses support the accuracy of reported genomic GC content in three compositionally divergent species.

### Observations in two eukaryotic systems are consistent with the *mutY* association

We asked whether the pattern might extend beyond prokaryotes (Supplementary Fig. 2; Supplementary Tables 15–17). Among 20 species of the yeast genus *Malassezia*, only *M. cuniculi* lacks *mutY*. Its GC at fourfold-degenerate sites is 69.6%, against 79.2% expected from its twofold-degenerate sites, where only transitions are silent (95% prediction interval, 76.2–82.3%). Seven of eight lineages of eukaryotic microbes without *mutY* deviated in this direction, but the trend was not significant (*P* = 0.07). In BXD mice (Sasani et al. 2022), the D haplotype at the *Mutyh* locus was associated with more G:C→T:A mutations (1.57-fold, 95% confidence interval, 1.41–1.75) but no detectable change in other classes, lowering the implied equilibrium GC from 20.0% to 18.3%. These observations raise the possibility that the association between MutY-mediated DNA repair and nucleotide composition reflects a broader evolutionary principle extending across domains of life.

## Discussion

Here, we provide new insights into prokaryotic genome evolution by linking substantial departures from phylogenetic expectations of nucleotide composition to the evolutionary turnover of DNA maintenance machinery, two aspects of genome evolution that have largely been investigated independently. Extending the bacterial clade-based work of Mahajan and Agashe (2022) to a broader survey encompassing Bacteria and Archaea, we identify candidate transitions in both directions and across diverse ecological settings. The predominance of large GC losses and their tendency to originate in GC-rich lineages highlight an asymmetry in the observed distribution of transitions, although ancestral composition also constrains the magnitude of possible change. The principal advance is the convergence of shift-centered, gene-family-wide and outgroup-polarized evidence implicating *mutY* as a candidate driver of these transitions.

Genome composition is an evolutionarily plastic trait, shaped by lineage-specific changes in both mutational processes and the forces governing mutation fixation. The association between rare-variant-inferred GC equilibrium and observed GC content extends earlier studies of bacterial polymorphism (Hershberg and Petrov 2010; Hildebrand et al. 2010) and is consistent with direct evidence for variation in mutation bias from mutation-accumulation experiments (Long et al. 2018). Additional processes, such as recombination, may further modulate genomic GC content through their effects on the efficacy of selection or biased allele transmission, complementing the contribution of lineage-specific mutation biases (Lassalle et al. 2015; Torrance et al. 2025). Changes in rare-variant-inferred GC equilibrium thus provide an estimate of the extent to which mutational biases accompany evolutionary shifts in genome composition.

The strong association of *mutY* is mechanistically plausible given its established role in oxidative base-excision repair. Previous cross-species studies identified associations between repair capacity and GC content, including associations involving *mutY* itself (Garcia-Gonzalez et al. 2012; Acosta et al. 2015), and recent work has linked loss of other DNA glycosylases to reduced genome size and GC content in a freshwater family of Chloroflexota (Serra Moncadas et al. 2026). Our results extend these observations by identifying reciprocal associations with GC loss and gain, demonstrating that *mutY* ranks highly relative to thousands of other gene families, and showing that the greater GC difference occurs in the lineage with inferred turnover. These data are especially informative in light of Kalogiannis and Eyre-Walker (2024), who found little consistent evidence for repair-gene effects on bacterial polymorphism and lacked phylogenetically independent *mutY* contrasts. The smaller association in global phylogenetic regressions suggests that the transition-centered design captures a dimension of genome evolution not adequately summarized by cross-sectional associations alone. Limited observations in a yeast and in mice point in the same direction, but our conclusions concern prokaryotes.

Although *mutY* showed the strongest bidirectional association with GC shifts, most lineages undergoing GC reduction retained the gene, implicating additional mechanisms. Species lacking *mutY* exhibited elevated relative rates of G:C-to-T:A rare variants, while compositional differences between species with and without *mutY* increased with protein divergence. The contrasting patterns observed for *mutT* and the variation in the *mutY* association across terminal oxidase profiles suggest that the compositional consequences of DNA repair gene turnover depend on genetic background and cellular physiology. Furthermore, reduced symbionts exhibit markedly divergent nucleotide compositions despite lacking several detectable DNA repair genes, consistent with previous evidence of AT-biased mutation in GC-rich *Hodgkinia* (Van Leuven and McCutcheon 2012). Together, these findings favor a context-dependent model in which DNA repair turnover is one component of compositional evolution rather than a necessary or sufficient determinant of its direction.

The consequences of compositional transitions extend beyond synonymous sites. The dependence of amino-acid and codon frequencies on genome GC content is well established (Knight et al. 2001); our data quantify how strongly this relationship manifests during discrete evolutionary contrasts in conserved proteins. The greater relative protein branch lengths accompanying GC loss, including in lineages that retain genome size, are consistent with changes in substitution dynamics, although altered mutation rates, relaxed purifying selection and compositional artifacts cannot be distinguished here. The association of *trhO* with GC-poor lineages is also intriguing given reported associations among GC content, codon use, tRNA gene content and tRNA modifications (Diwan and Agashe 2018; Sakai et al. 2019). Whether this association reflects translational accommodation, shared ecology or another evolutionary process remains an open question.

Genome reduction and host restriction represent important, but not exclusive, contexts for GC loss. In several symbionts, large losses coincide with substantial genome reduction, compatible with diminished efficacy of selection and reduced recombination in small, bottlenecked populations. We did not estimate effective population size or recombination directly. Other lineages underwent substantial GC loss without marked genome contraction, consistent with multiple evolutionary routes to low GC. Previous work on free-living *Prochlorococcus* likewise linked genome streamlining to lower GC and loss of DNA maintenance genes (Dufresne et al. 2005). Conversely, the GC gains identified here were not typically associated with genome expansion, and no tested gene explained the gain in the examined *Nitrosopumilus* lineage. Recurrent gains within Nitrosopumilaceae therefore highlight the importance of investigating GC increases as an evolutionary phenomenon in their own right.

Several limitations define the scope of our conclusions. First, the inferred shifts are deviations from a specified gradual-evolution model; heterogeneous evolutionary rates and non-stationary sequence evolution may affect their number and localization, whereas the bounds on GC content had little effect. For 193 of 694 large shifts, an opposite shift occurs on the ancestral path, and the largest inferred loss (42 percentage points) may combine multiple events. Compositional convergence can distort inferred phylogenies (Foster 2004) and may also affect branch lengths, particularly in rapidly evolving symbionts. Second, 527 large shifts lack an isolate genome, the gene analyses encompass 507 shifts with suitable assemblies, and absence calls remain uncertain for divergent or fragmented homologues. The held-out and alternative-annotation comparisons do not constitute entirely independent sequencing cohorts. Third, fourfold-degenerate sites are not necessarily neutral, and parsimony-based polarization may misassign recurrent substitutions, particularly under large compositional differences. The rare-variant estimates also depend on sampling and ancestry assignment. Finally, correlated gene turnover, genome reduction, population structure and ecological transitions may generate associations without a direct causal relationship. Oxygen-related gene presence and broad isolation categories are imperfect proxies for physiology and lifestyle; informative isolation metadata were available for only 39% of species. These limitations motivate composition-aware phylogenetic validation and independent population-level evidence before causal interpretations are warranted.

In conclusion, major departures from gradual GC evolution are recurrent across prokaryotic diversity and are accompanied by changes in substitution patterns and conserved-protein composition. The unusually consistent bidirectional association with *mutY* identifies the evolution of oxidative DNA damage repair as a plausible contributor to this process, while the heterogeneity of natural lineages underscores the importance of genetic background, ecology and fixation dynamics. By connecting gene-family turnover to transitions in genome composition rather than to composition alone, this study provides a framework for distinguishing candidate drivers from consequences of genome evolution.

## Methods

### Genomes and composition

Metadata, reference trees and nucleotide sequences of conserved genes were obtained from GTDB release 232 (15 April 2026; Parks et al. 2025; GTDB 2026). The marker sets comprised 120 bacterial and 53 archaeal single-copy genes. Codons were counted across 901,341 assemblies, excluding the first codon of each gene. GC at fourfold-degenerate third codon positions (GC4) was calculated by pooling eligible positions across genes. GC4 is used as a proxy for composition at relatively weakly constrained sites, not as evidence of strict neutrality. Species representatives were retained if they were at least 70% complete and at most 5% contaminated, according to CheckM and CheckM2 (Chklovski et al. 2023), and had at least 1,500 fourfold-degenerate codons. This left 174,698 representatives.

### Detection of abrupt shifts

Genomic GC content was modeled as Brownian motion along each tree. For every branch we estimated the state below it from its descendants, and the state above it from all other species. The difference was divided by the square root of its expected variance per unit rate, and scaled by a robust standard deviation (median absolute deviation / 0.6745). Branches exceeding 5 standard deviations that were also local maxima were treated as shifts. The tree was divided at those branches, and the procedure was repeated until no further branch qualified. Shifts falling below the threshold after recalculation were removed. Thresholds of 4 and 6 yielded 3,560 and 681 shifts. Two sister branches sometimes fitted a shift equally well, and such ties were decided by numerical rounding. An explicit tie rule gave 1,626 shifts, which included 1,565 of the 1,587 reported and 684 of the 694 large ones. It retained 502 of the 507 shifts tested for repair genes, with *mutY* counts of 61 / 6 for losses and 2 / 39 for gains. To calibrate the procedure, we simulated Brownian motion 1,000 times on both trees, using the estimated rates and the observed set of species. The entire iterative procedure was rerun on each simulated data set, including estimation of the robust standard deviation. At the threshold of 5, we detected no shift in 829 simulations, one in 152, two in 18 and three in one. Of these 191 false shifts, 49 were of at least 10 percentage points, with at most one per simulation. Thresholds of 4 and 6 gave means of 20.1 (maximum, 36) and 0 (Supplementary Fig. 3a,b; Supplementary Table 18). This calibration assumes a single evolutionary rate within each tree. To assess the effect of the bounds on GC content, we repeated the detection on logit-transformed GC. This gave 1,319 shifts, of which 1,261 were on the same branch as a reported shift (Supplementary Fig. 3c; Supplementary Table 19). The 91 large shifts that were not recovered mostly fell just below the threshold (median, 4.9 standard deviations). Applying the criteria for large, well-supported shifts to the logit-scale results gave 623 shifts, comprising 409 losses and 214 gains. Of the 507 shifts tested for repair genes, 448 were recovered, with *mutY* counts of 57 / 6 for losses and 2 / 36 for gains. We also simulated Brownian motion 1,000 times on the logit scale, which keeps GC within its bounds. The mean number of false shifts was 0.19 when detection was run on logit-transformed GC (maximum, two) and 0.26 when it was run on GC (maximum, four). Shifted lineages were compared with up to 25 of the nearest species in the parental regime. Genome sizes were corrected for estimated completeness. To test dependence on branch lengths, we replaced each length with the difference in relative evolutionary divergence between its ends and repeated the detection. Of the 507 shifts tested for repair genes, 326 were recovered in this way, with *mutY* counts of 46 / 4 for losses and 1 / 22 for gains.

### Within-species variation in GC

Genomes at least 80% complete with at most 3% contamination were compared with their species median, using species with at least five such genomes. Core-gene deviation was the codon-weighted mean of gene-by-gene differences from the species median.

### Substitution patterns

Substitutions at fourfold-degenerate sites were assigned by parsimony in species triplets consisting of two close species and an outgroup. We used genes of equal length in all three species and codons with identical first and second positions. At least 80% of a gene’s codons had to meet this condition in clade-level triplets, and 55% in branch-level triplets. For clade-level analysis, triplets required at least 1,500 sites, at least 60 substitutions, and divergence of at most 0.30 within the pair and 0.45 to the outgroup. This left 40,374 triplets with all members in one regime. Equilibrium GC was calculated from the per-site rates of change toward GC and toward AT. For branch-level analysis, each shifted lineage was compared with two unshifted relatives. Reference spectra came from triplets of unshifted relatives only. Class-specific rates were divided by total divergence, which was required to be below 0.6.

### Rare variants and comparison across shifts

We analyzed 5,960 species with at least 10 genomes, sampling at most 150 genomes per species (220,599 genomes in total). Variants were called at fourfold-degenerate sites in genes of equal length present in at least eight genomes, at codons with invariant first and second positions. A variant found in one genome was treated as derived. Genes in which a genome carried more than two such variants were excluded for that genome, to limit the effect of recombination. Species with at least 30 single-genome variants, and at least three in each direction, were retained (5,168 species). The GC implied by mutation was the equilibrium value of the resulting rates. For each shift, we compared median logit values for the shifted lineage and up to five nearest relatives. The reported ratio was the summed change in rare-variant-implied GC divided by the summed change in present GC4. Confidence intervals were obtained by bootstrapping groups of shifts that shared relatives.

### Repair and replication genes

For each shift we selected one shifted and one unshifted genome, each at least 95% complete with at most 3% contamination and at most 300 contigs. Control pairs came from the same phylum, had similar divergence, and differed by less than 3 GC points. The first set comprised 349 shifts, beginning with the largest, and 166 control pairs. The remaining 158 eligible shifts were analyzed later with the same procedure. In total 1,314 genomes were analyzed. Genes were predicted with Pyrodigal 3.7.1 (Larralde 2022) and searched with PyHMMER 0.12.3 (Larralde and Zeller 2023) using 41 NCBI protein family models (Li et al. 2021). Each protein was assigned to its best-scoring family. A gene was called present at 0.6 times the curated score cutoff; results for *mutY* remained significant in both directions at 0.35 and 0.8 times. Losses and gains were compared with two-sided sign tests, and *P* values were adjusted for 37 genes by the Benjamini–Hochberg method (Benjamini and Hochberg 1995). To detect missed copies, the 108 genomes scored as lacking *mutY* in pairs that differed were searched in all six reading frames with DIAMOND 2.2.9 (Buchfink et al. 2021) against representative MutY and endonuclease III proteins. A locus was called *mutY*-like if its best MutY score exceeded its best endonuclease III score by more than 20 bits and it covered at least 70% of the reference.

### Oxygen-related genes

We used five COG families as markers of oxygen use: heme–copper oxidase subunit I (COG0843), cytochrome *bd* oxidase subunit I (COG1271), two catalases (COG0753 and COG0376) and superoxide dismutase (COG0605). Pairs with the same terminal oxidases had the same state for the first two. Adjusted differences came from linear regression of the GC difference on differences in log genome size and in the five genes, with heteroscedasticity-robust standard errors.

### Scans of all gene families

Gene families were taken from the COG 2024 database (Galperin et al. 2025). For the scan of shifted lineages, predicted proteins were compared with up to 20 representative proteins per family using DIAMOND. Each protein was assigned to its best match, requiring *E* ≤ 10^−5^ and at least 50% coverage of both sequences. Families that differed in at least 30 pairs were tested. The score for GC-losing lineages was (lacks − uniquely has) / √(lacks + uniquely has). The score for GC-gaining lineages had the opposite sign. Families were ranked by the sum of the two scores and by the smaller of the two. *mutY* calls agreed with those from profile models in 95% of genomes. The second scan used the family assignments published with the database, for 2,273 species matched to GTDB. For each family we compared non-overlapping pairs of species that differed in its presence, with the size adjustment described below for KEGG. Families with at least 60 pairs were tested. For phylogenetic regression, GC was regressed on gene presence and log genome size using independent contrasts on the GTDB trees. Internal branches were scaled by Pagel’s λ, chosen by maximum likelihood for the *mutY* model (0.99 for the COG 2024 species and 1 for KEGG). The same value was used for all families. To classify the direction of shifts, we fitted ridge-penalized logistic models to gene-content differences and genome-size ratio. Each phylum with at least eight shifts was withheld in turn, with smaller phyla combined into one group. Confidence intervals came from 1,000 bootstrap samples. Models trained on permuted labels gave an area under the curve of 0.51.

### KEGG analyses

Orthology assignments were retrieved from KEGG (Kanehisa et al. 2025) and matched to GTDB by assembly accession, giving 10,403 genomes from 7,923 species. A gene was scored as present in a species if found in at least 80% of its genomes and absent if found in at most 20%. For each gene we selected non-overlapping pairs of nearest species that differed in its presence. GC difference was regressed on log_2_ genome-size ratio, and the intercept was taken as the size-adjusted difference. The comparison set comprised 170 randomly drawn orthologs, each present in at least 600 KEGG genomes and with at least 30 informative pairs. Most were drawn from the gene content of 12 diverse reference genomes. For each pair that differed in *mutY*, the ancestral state was inferred from outgroup species in the KEGG set. We used the smallest enclosing clade with at least five outgroup species. We called a loss if at least 80% of them had the gene and a gain if at most 20% had it. GC was expressed relative to the outgroup median. Random gene families with at least 20 losses and 20 gains were analyzed in the same way. To test whether lineages lacking *mutY* were further from equilibrium, we used species triplets in which both close species lacked the gene or both carried it. We took the logit difference between equilibrium and present GC, subtracted the median of triplets with similar present GC, and compared the two groups with a two-sided Mann–Whitney test.

### Protein composition, evolutionary rate and habitat

Amino-acid composition was calculated from codon counts in the conserved genes. The change was half the sum of absolute differences in amino-acid shares between a shifted lineage and its relatives. Comparison with unshifted pairs used a log–log regression of this measure on divergence, fitted to 328 control pairs. The relative rate was the mean distance from the parental node to species of the shifted lineage, divided by the mean distance to its unshifted sister species. It was compared with the median of up to three unshifted branches from the same phylum, with similar stem length and the same terminal or internal status. Isolation sources in NCBI metadata were assigned to six broad habitats by keywords. Species without an informative entry were excluded.

### Experimental evolution data

Mutation counts for *E. coli* strains were taken from Table 2 of Foster et al. (2015), and equilibrium GC was calculated from an ancestral GC of 50.8%. Confidence intervals assume Poisson-distributed counts. For the long-term evolution experiment, we tallied substitutions outside masked regions from the curated mutation lists of the LTEE-Ecoli repository (doi:10.5281/zenodo.7447457).

### Symbiont genomes and raw reads

Genomes of *Hodgkinia*, *Vidania* and *Tremblaya* were downloaded from NCBI because most fail GTDB quality criteria. We analyzed genomes with at least seven of eight conserved genes. Reads were mapped with minimap2 (Li 2018) to a combined reference of symbiont genomes and free-living relatives, retaining alignments with at least 90% identity over at least 70 bp. We used subsets of the forward reads from SRR32194080 (2.8 million), SRR24873208 (6.9 million), ERR16728395 (5.6 million) and ERR16728394 (4.0 million). GC content of *P. damselae* was measured in the first reads of seven runs from separate submissions (SRR37330873, SRR6919954, SRR24582237, SRR31098832, SRR33666262, SRR13001264 and SRR3628273).

### Eukaryotic comparisons

Protein and coding sequences of 706 single-celled eukaryotes were obtained from NCBI. A protein was called MutY if its score against the NCBI MutY model (TIGR01084) exceeded its score against the endonuclease III model (TIGR01083) by more than 40 bits. We searched the genome sequences of 67 of the 262 species in the eight lineages without the gene, including both *M. cuniculi* assemblies, in six frames with DIAMOND and found only short, weak matches to MutY (at most 55 bits). For *Malassezia*, codons of 3,067 shared genes were aligned to *M. equina* proteins, and fourfold GC was regressed on twofold GC (quadratic fit) across the 19 species with *mutY*. For the other lineages, deviations from a cubic fit across 382 species with *mutY* were compared with the median of the closest relatives that retain the gene, and tested with a two-sided sign test across lineages. For mice, we used 63,914 published mutations from 94 BXD lines. Rates were calculated per generation and callable base pair, and compared between 55 lines with the D haplotype and 38 with the B haplotype. Line BXD68, which carries a further *Mutyh* mutation, was analyzed separately. Confidence intervals came from resampling lines, and equilibrium GC was calculated from a genomic GC of 42.3%.

### Statistics

Paired comparisons used Wilcoxon signed-rank tests unless stated otherwise, and all tests were two-sided. Bootstrap intervals used at least 4,000 resamples, except where stated. The adjusted *mutY* rare-variant estimate was the intercept of a regression on the GC difference between species, with heteroscedasticity-robust standard errors. No statistical method was used to predetermine sample size. Analyses used Python 3.13 with NumPy, pandas, SciPy, statsmodels and scikit-learn.

### Use of artificial intelligence

Claude (Anthropic) and ChatGPT (OpenAI) generated and executed analysis code and assisted in drafting the manuscript, under author direction.

## Data availability

The genome assemblies, phylogenetic trees and gene sequences are available from GTDB release 232 (https://data.gtdb.ecogenomic.org/releases/release232/232.0/), NCBI, KEGG (https://www.kegg.jp) and the COG 2024 database (https://ftp.ncbi.nlm.nih.gov/pub/COG/COG2024/data/). Sequencing runs are available from the European Nucleotide Archive under the accessions given in Methods. Download addresses, checksums and accession lists for all input datasets are included in the repository described under Code availability. Mouse mutation data are available from Sasani et al. (2022) (https://github.com/tomsasani/bxd_mutator_manuscript). Results tables are provided as Supplementary Tables 1–19, and source data are provided as a supplementary file.

## Code availability

All analysis code, software versions, accession lists, result tables and figure scripts are available at https://github.com/Georgakopoulos-Soares-lab/prokaryotic-gc-shifts, under the MIT License for code and CC BY-SA 4.0 for data.

## Supporting information

Supplementary Figures 1-3 and table descriptions

## Acknowledgements

This work was supported by start-up funds from The University of Texas at Austin awarded to I.G.S.

## Author contributions

I.G.S. conceived and designed the study, developed the methodology, performed the computational analyses, interpreted the results, prepared the figures and wrote the manuscript.

## Supplementary information

- **Supplementary Figure 1.** Robustness of the association between *mutY* and GC.
- **Supplementary Figure 2.** *mutY* in two eukaryotic systems.
- **Supplementary Figure 3.** Calibration of shift detection and its dependence on the scale of GC.
- **Supplementary Tables 1–19.** Shifts, repair genes, gene scans, robustness checks, eukaryotic comparisons and calibration.
- **Source data.** Values plotted in every figure panel.

