## Supplementary Figures 1-3 and table descriptions for "Bidirectional shifts in prokaryotic genome composition are associated with mutation bias and MutY-mediated DNA repair"

### Supplementary Information

#### Supplementary Figures

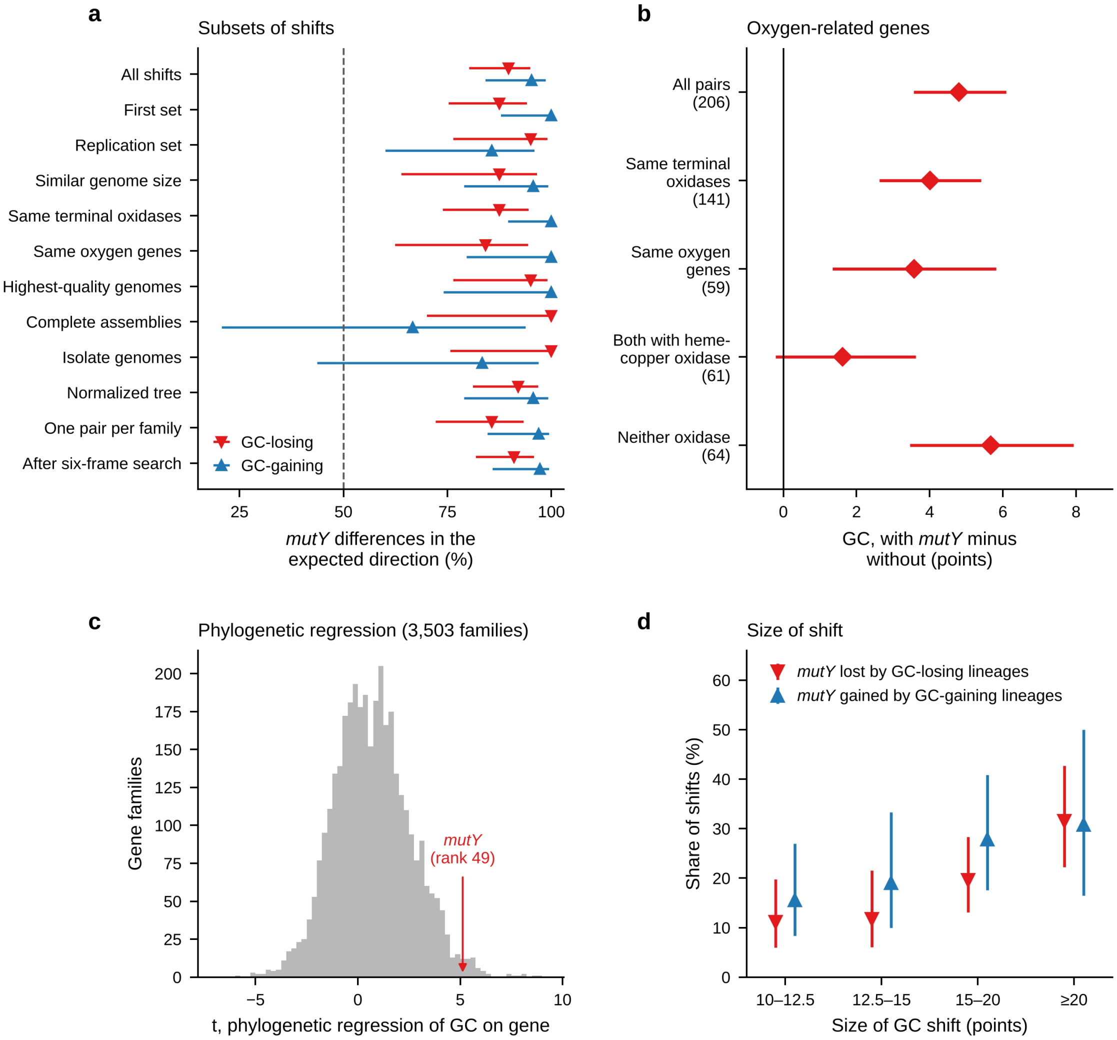


**Supplementary Figure 1. Robustness of the association between *mutY* and GC.** (a) Share of *mutY* differences in the expected direction (lost in GC-losing lineages, gained in GC-gaining lineages) in subsets of shifts, with 95% Wilson confidence intervals. The dashed line marks no association. (b) GC difference between COG 2024 species pairs that differ in *mutY*, by presence of oxygen-related genes (mean, bootstrap 95% confidence interval); numbers of pairs are in parentheses. (c) $t$ statistics from phylogenetic regression of GC on the presence of each gene family. (d) Share of shifts in which *mutY* changed in the expected direction, by size of shift, with 95% Wilson confidence intervals.

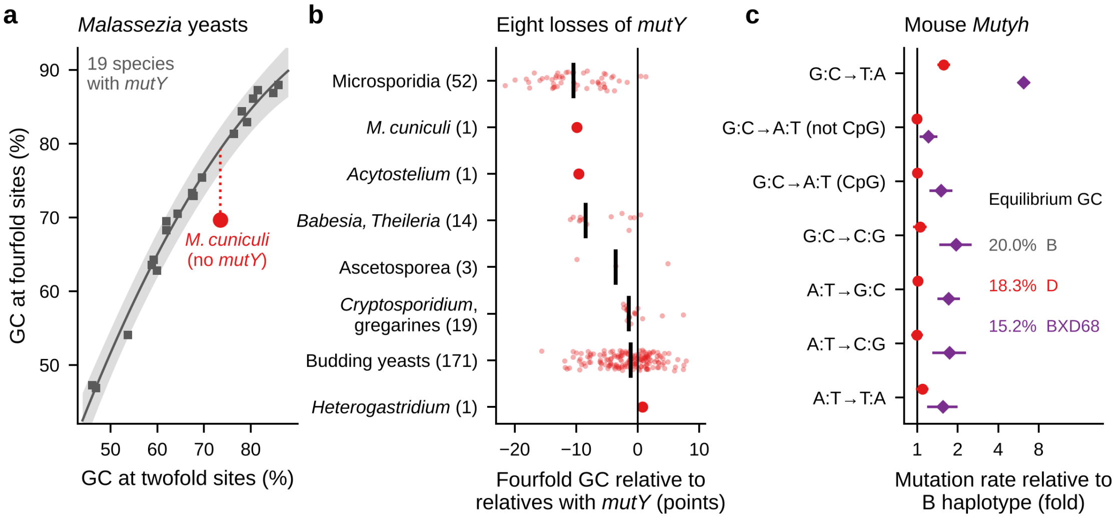


**Supplementary Figure 2. *mutY* in two eukaryotic systems.** (a) GC at fourfold- and twofold-degenerate sites of 3,067 shared genes in 20 *Malassezia* species. The curve is a quadratic fit to the 19 species with *mutY*, and the band is its 95% prediction interval. (b) Fourfold GC in eukaryotic microbes without *mutY*, relative to the median of relatives that retain it, after removing the relationship with twofold GC. Dots are species, black lines are medians, and numbers of species are in parentheses. (c) Rate of each class of inherited mutation in BXD mice with the D haplotype at *Mutyh* (circles; 55 lines) and in line BXD68, which has a further *Mutyh* mutation (diamonds), relative to 38 lines with the B haplotype. Bars are 95% confidence intervals from resampling lines, or from Poisson counts for BXD68. Equilibrium GC is the value toward which mutation leads.

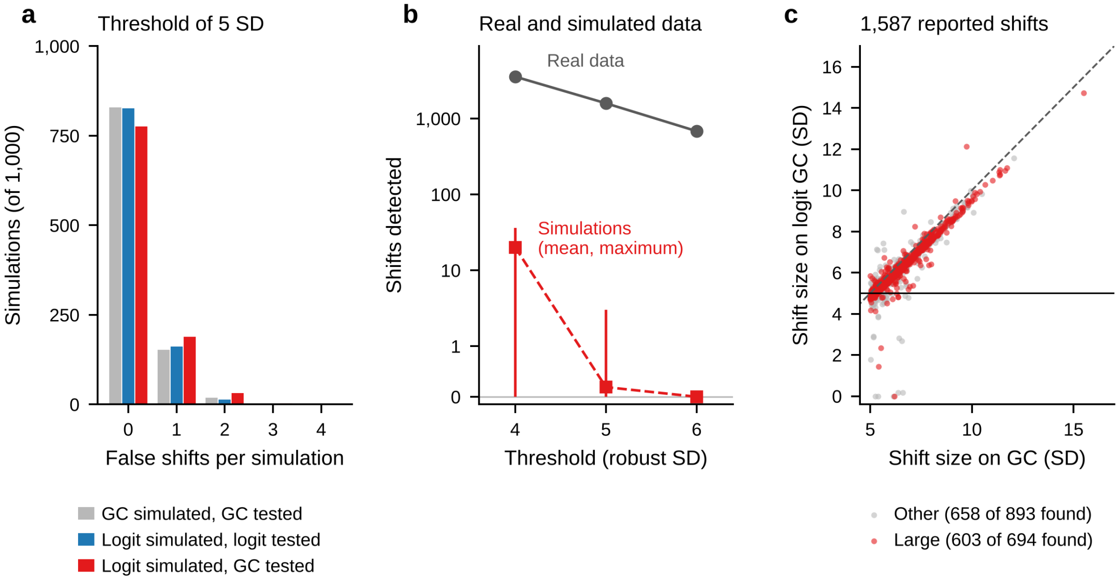


**Supplementary Figure 3. Calibration of shift detection and its dependence on the scale of GC.** (a) Number of shifts detected in each of 1,000 simulations of gradual evolution, for three combinations of simulated and tested scale. (b) Number of shifts at three detection thresholds in the real data and in simulations of Brownian motion in GC. Squares are means and vertical lines extend to the maximum. (c) Size of the 1,587 reported shifts, in robust standard deviations, when detection is run on GC and on logit-transformed GC. The horizontal line marks the threshold, and the dashed line marks equality. The key gives the number detected on the same branch on the logit scale.

### Supplementary Tables

The tables are provided as one Excel workbook, with one sheet per table.

| Table | Contents |
| --- | --- |
| Supplementary Table 1 | All 1,587 abrupt shifts. GC in %, sizes in Mb. Repair-gene columns are filled only where repair_genes_tested is TRUE; “absent” means missing from the shifted genome and present in the relative. GC4 is GC content at fourfold-degenerate sites of conserved genes, in %. detected_on_logit_GC marks shifts found on the same branch when detection was run on logit-transformed GC. |
| Supplementary Table 2 | Rare-variant-implied and present GC4 on both sides of 79 shifts. ratio_of_logit_changes is the change in rare-variant-implied GC divided by the change in present GC4, both on a logit scale. |
| Supplementary Table 3 | Genome pairs in which the shifted genome lacks a gene, or uniquely has it: 349 shifts in the first set, 158 in the replication set, all 507, and 166 control pairs. Two-sided sign tests; q corrected across 37 genes within each set. |
| Supplementary Table 4 | Shifts in which *mutY* changed, by size of the change in genomic GC, with 95% Wilson confidence intervals. |
| Supplementary Table 5 | Counts of *mutY* differences in subsets of the 507 shifts, with two-sided sign tests and 95% Wilson confidence intervals. |
| Supplementary Table 6 | GC difference between COG 2024 species pairs that differ in *mutY*, by presence of oxygen-related genes. Species with *mutY* minus species without, in percentage points. |
| Supplementary Table 7 | Nearest non-overlapping species pairs differing in one gene. Differences are species with the gene minus species without, in GC percentage points. |
| Supplementary Table 8 | 2,800 COG families in 507 shifted lineages and their relatives. Scores are signed square-root sign statistics. |
| Supplementary Table 9 | 3,503 COG families in independent species pairs from the COG 2024 genomes. Differences are species with the gene minus species without. |
| Supplementary Table 10 | GC regressed on gene presence and log genome size across COG 2024 species (Pagel lambda 0.99), ranked by t. |
| Supplementary Table 11 | 365 KEGG species pairs that differ in *mutY*, with the change inferred from outgroup species. |
| Supplementary Table 12 | Change in amino-acid share of conserved proteins per 10-point rise in genomic GC, across 694 large shifts. |
| Supplementary Table 13 | Rate of protein evolution in large shifts relative to matched unshifted lineages. |
| Supplementary Table 14 | Competitive mapping of forward-read subsets to symbiont genomes and free-living relatives. |
| Supplementary Table 15 | GC (%) at twofold- and fourfold-degenerate sites of 3,067 shared genes in 20 Malassezia species. The expected value is a fit to the 19 species with *mutY*. |
| Supplementary Table 16 | 262 eukaryotic microbes in eight lineages without a detected *mutY*, with fourfold GC relative to relatives that retain the gene, after removing the relationship with twofold GC. |
| Supplementary Table 17 | Rates of inherited mutations in 94 BXD mouse lines, by haplotype at Mutyh, with 95% confidence intervals. Data from Sasani et al. 2022. |
| Supplementary Table 18 | Shifts detected in 1,000 simulations of gradual evolution under each model and threshold, and in the real data. |
| Supplementary Table 19 | All 1,319 shifts detected on logit-transformed GC, with the criteria for large, well-supported shifts applied to them. |
